# Pupil size and microsaccade inhibition index listening effort during single-word recognition in noise

**DOI:** 10.64898/2026.12.19.775438

**Authors:** Hasan Colak, Ester Benzaquén, Mert Huviyetli, Xiaoxuan Guo, Helena Eschemann, William Sedley, Timothy D. Griffiths

## Abstract

Listening to speech in noise can be effortful, and upil and microsaccade (MS) dynamics have been proposed as objective indices of the cognitive demands of listening. However, previous work has relied largely on sentence materials, which confound the effort of recognising degraded speech with the cognitive demands of sentence comprehension. We address there the question of whether the difficulty of segregating and identifying single words in noise is indexed by pupil dilation and MS. Fifty-two adults aged 20–65 years completed easy and difficult word-in-noise conditions at signal-to-noise ratios set relative to each listener’s threshold while pupil size and MS were recorded concurrently. Participants also completed a cognitive test battery. Difficult listening reduced accuracy and elicited larger pupil dilation than easy listening, demonstrating sensitivity to difficulty at the single-word level. MS inhibition was also greater under difficult listening, but this effect was more precise in timing, occurring mainly around target-word presentation, unlike the pupil response. In an age-stratified analysis, the effect of task difficulty on pupil dilation was larger in middle-aged than younger adults despite equivalent performance, which may reflect compensatory recruitment of additional cognitive resources. MS rate remained sensitive to listening difficulty in both age groups. Finally, exploratory analyses controlling for age showed that greater pupil dilation during difficult listening was associated with poorer non-verbal reasoning, auditory working memory, and inhibitory control. These findings show that pupil and MS dynamics capture distinct aspects of listening effort during single-word recognition, and reveal variation related to age and individual cognitive capacity.

**Significance Statement:** Difficulty understanding speech in noise is a common everyday complaint, and measuring the effort it demands is central to understanding and treating it. Most objective measures use sentences, which confound the effort of recognising degraded speech with language and memory demands. Using single words, we isolate the effort specific to word-in-noise recognition and show that pupil dilation and MS track listening difficulty at this level. We further find that this effort is sensitive to age even between younger and middle-aged adults and, in exploratory analyses, relates to individual differences in cognitive ability. Together, these findings deepen our understanding of the cognitive cost of listening and support single-word paradigms as a promising approach for isolating and measuring effort in speech-in-noise recognition.

## Introduction

Speech-in-noise listening is ubiquitous in everyday life, in which target speech is commonly challenged by competing noise (e.g. other people speaking or environmental sounds). Listening to speech in noisy backgrounds requires the listener to allocate mental resources to comprehend the target and maintain the conversation, a demand commonly referred to as listening effort (Pichora-Fuller et al., 2016).

Pupillometry has been used extensively as an objective index of the cognitive load associated with listening effort (Winn et al., 2018). Task-evoked pupil dilation has been linked to activity in the locus coeruleus–noradrenaline (LC–NA) system, which plays an important role in regulating arousal and attention during cognitively demanding tasks (Aston-Jones & Cohen, 2005; Joshi & Gold, 2020). Accumulating evidence suggests that pupil dilation typically increases as listening becomes more demanding, for example when speech is presented at less favourable signal-to-noise ratios (SNRs) or when intelligibility is reduced (Ohlenforst et al., 2017; Wendt et al., 2018; Zekveld et al., 2010). This relationship has been observed consistently across listening tasks using sentence materials. However, the pupil response develops slowly, often peaking after speech offset and remaining elevated beyond it. It may therefore capture a broad combination of arousal, sustained engagement, decision-making and sentence comprehension rather than the precisely timed demands of separating words form noise.

Eye movements have recently been proposed as a complementary index to listening effort measured by pupil dilation (Contadini-Wright et al., 2023; Herrmann & Ryan, 2024). During speech-in-noise listening, more difficult listening has been associated with reduced eye movements (Contadini-Wright et al., 2023; Cui & Herrmann, 2023; Herrmann et al., 2026; Herrmann & Ryan, 2024; Herrmann et al., 2025). Microsaccades (MS) are spontaneous, involuntary fixational eye movements that occur at a rate of approximately 1–2 Hz (Rolfs, 2009) and their generation and modulation involve the superior colliculus and frontal eye fields (Hafed et al., 2009; Hsu et al., 2021). During demanding listening, MS rate decreases as listening becomes more demanding (Contadini-Wright et al., 2023). This oculomotor reaction appears to be influenced by interaction between attention and auditory systems in which listeners might reduce visual exploration to prioritise the processing of degraded speech. Importantly, work manipulating the position of target keywords within a sentence found that MS inhibition occurred largely in the window in which those keywords were presented (Contadini-Wright et al., 2023). This raises the possibility that MS rate may index the instantaneous allocation of auditory attention and provide greater temporal precision than pupil dilation.

An important limitation of the existing literature is that both pupil dilation and microsaccade studies have relied largely on sentence-level speech-in-noise listening. Although sentences are more naturalistic, they also recruit syntactic processing, semantic integration and working memory, making it difficult to separate the effort involved in recognising degraded speech from the broader demands of sentence comprehension. Isolated words reduce these sentence-level demands and allow listening effort to be examined more directly during spoken-word recognition. Evidence from pupillometry studies using single words is not consistent across studies. Some have reported larger pupil responses under more difficult listening conditions (Colby & McMurray, 2021; Kuchinsky et al., 2013), whereas Lau et al. (2019) found difficulty effects for sentences but not isolated words. For microsaccades, modulation by listening difficulty has so far been tested only for sentences, where the observed reduction may reflect the demands of sentence comprehension rather than those of recognising degraded speech.

The present study addressed whether listening difficulty modulates pupil dilation and MS rate during the recognition of isolated words in noise, thereby reducing the sentence-level language and memory demands present in earlier work. We then examined the effects of task difficulty separately in younger and middle-aged participants to determine whether similar patterns of pupil dilation and MS inhibition were evident in both age groups. Finally, we collected a cognitive test battery for exploratory analysis, to investigate whether listening effort obtained from single words taps into individual differences in cognitive function.

## Materials and Methods

### Participants

A total of 61 participants were recruited from the Newcastle University volunteer database and local research volunteering organisations. The study was approved by the Newcastle University Ethics Committee, and written informed consent was obtained from all participants.

All participants were native English speakers and had normal or corrected-to-normal vision. They also reported no hearing loss and no diagnosed cognitive or neurological impairments (e.g. traumatic brain injury, multiple sclerosis). Nine participants were removed from the dataset due to a significant amount of missing eye data (excessive eyeblinks, eye movements away from the fixation cross, or lack of valid black-and-white screen recordings for pupil size normalisation). The final dataset included 52 participants (36 female, 16 male) aged between 20 and 65 years (Mean = 39.22, SD = 17.09). For the age-stratified analyses, we divided participants into younger and middle-aged groups. The younger group included 25 participants aged 20-35 years (Mean = 22.89, SD = 3.84; 18 female), and the middle-aged group included 27 participants aged 41-65 years (Mean = 54.34, SD = 8.07; 18 female). All participants underwent pure-tone audiometry using a modified Hughson-Westlake procedure at frequencies between 0.25 and 16 kHz using a clinical audiometer (AD629, Interacoustics). Pure-tone averages (PTAs) were calculated across 0.5, 1, 2 and 4 kHz. All participants had PTAs no poorer than 20 dB HL, indicating hearing within clinically normal limits. Participant’s audiometric thresholds averaged across both ears are shown in Figure 1.

**Figure 1.**
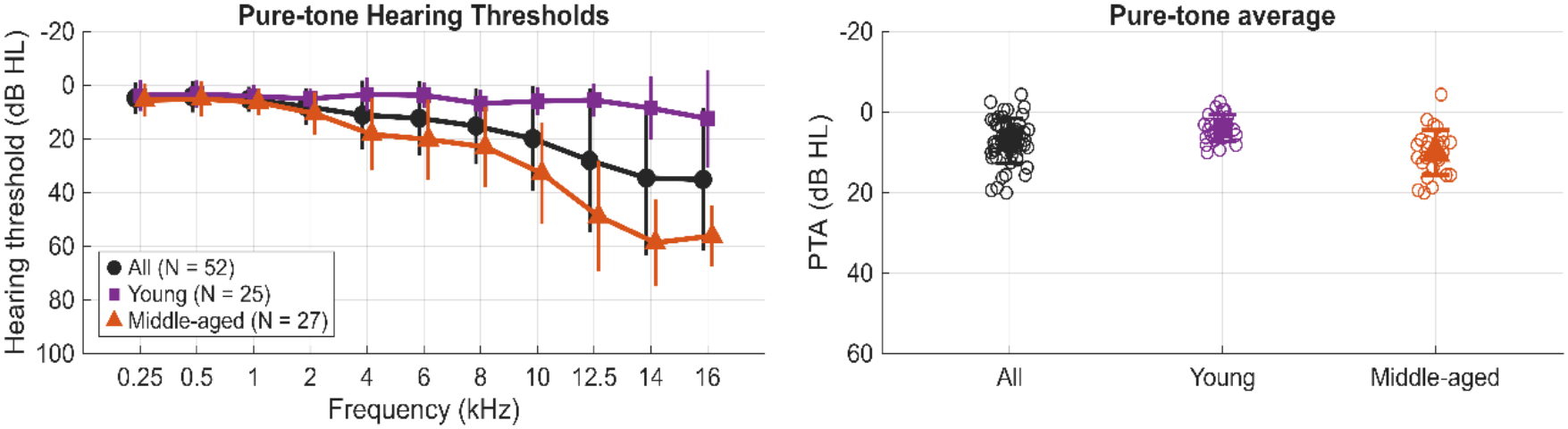
Audiometric thresholds. The left panel shows mean air-conduction hearing thresholds averaged across both ears from 0.25 to 16 kHz for the full sample (N = 52), younger adults (N = 25) and middle-aged adults (N = 27). Error bars represent standard deviation. The right panel shows individual pure-tone averages (PTAs), calculated across 0.5, 1, 2 and 4 kHz, for the full sample and each age group.

### Procedure

Computerised auditory tests were administered using Sennheiser HD 201 circumaural headphones, with stimuli presented via Psychtoolbox in MATLAB (2017a) or JavaScript in Google Chrome. Testing took place in a soundproof room, with participants seated in a comfortable chair 80 cm from the screen. Participants first completed the hearing test, followed by behavioural word-in-noise testing, which was used to estimate an individual behavioural threshold for each participant. This threshold was then used to set the signal-to-noise ratios (SNRs) for the main word-in-noise task, during which pupil size and microsaccades were recorded simultaneously.

Before the main task, participants viewed a white screen and a black screen for 30 s each. These recordings were used to estimate each participant’s pupil dynamic range, allowing task-evoked pupil dilation to be expressed relative to their own physiological response range and facilitating more accurate comparisons across individuals (Huviyetli et al., 2026). Pupil responses were recorded with an EyeLink 1000 Plus (SR Research, Ottawa, Canada) desktop-mounted eye-tracker, with participants’ heads stabilised using a chinrest. Calibration and validation were completed before recordings began. Participants then completed two fixed-SNR word-in-noise blocks: an easy condition set at threshold + 5.5 dB SNR and a difficult condition set at threshold + 1.5 dB SNR. These SNR levels were chosen deliberately to provide a difference in task difficulty while avoiding floor or ceiling effects and maintaining participant engagement throughout the task. Each block contained 50 trials, and block order was counterbalanced across participants. In the main eye-tracking blocks, the babble began 2 s before the target word, followed by a 2-s retention interval before the response options appeared. Trials were separated by a 4-s inter-trial interval.

After the eye-tracking task, participants completed a cognitive test battery. They first completed two custom JavaScript tasks. One assessed auditory working memory for tones and AM sounds, and the other was a matrix reasoning test. Following this, participants completed a set of paper-based cognitive tests in the following order: Listening Span, Stroop task, Trail Making Test A and B. Participants received monetary reimbursement for their participation. A summary of the experiment and the trial structure for the pupillometry task are presented in Figure 2.

**Figure 2.**
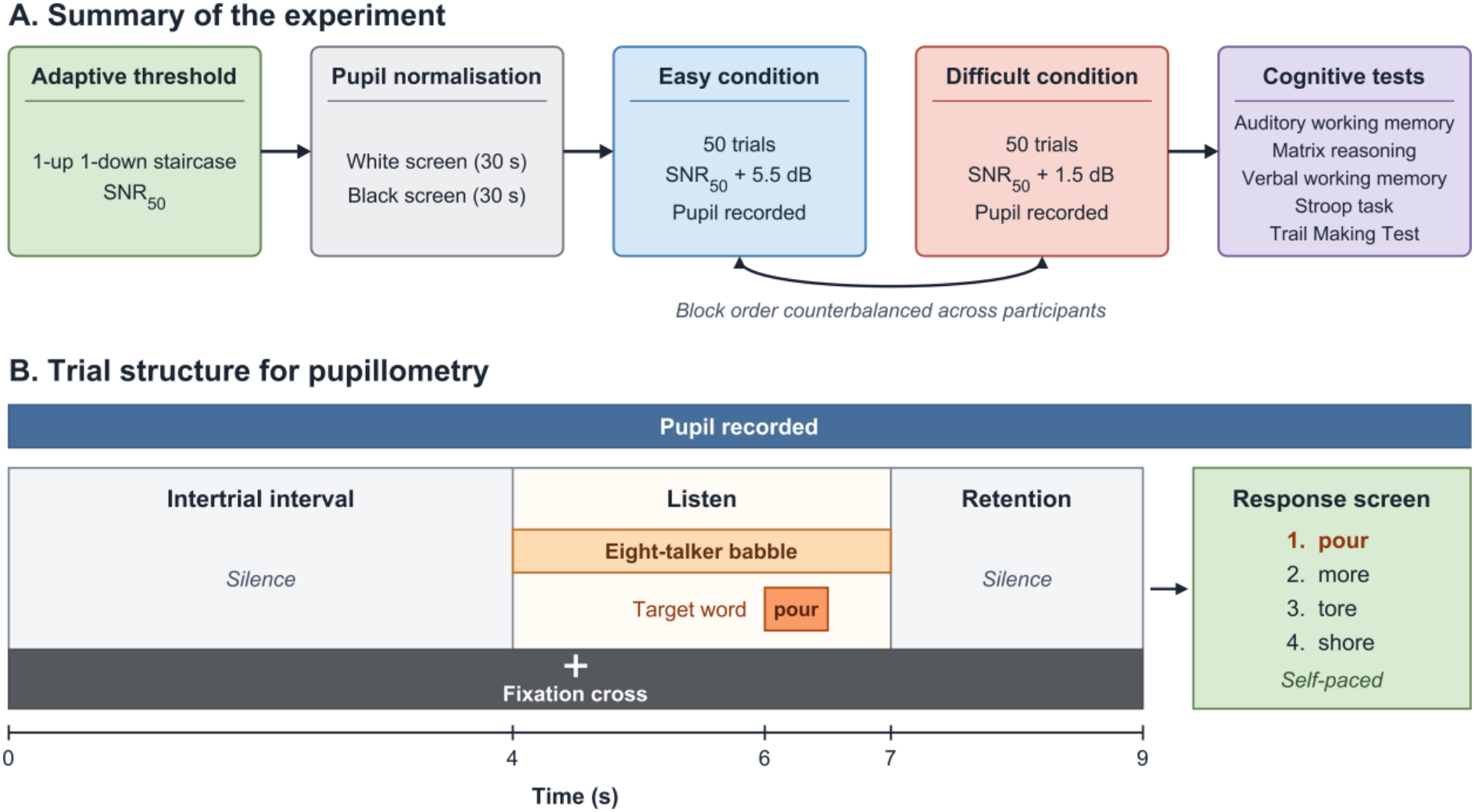
Experimental procedure and pupillometry trial structure. **(A)** Participants first completed an adaptive 1-up 1-down staircase to estimate the signal-to-noise ratio corresponding to 50% correct performance (SNR₅₀), followed by pupil normalisation using 30-s white- and black-screen recordings. They then completed 50 easy trials at SNR₅₀ + 5.5 dB and 50 difficult trials at SNR₅₀ + 1.5 dB while pupil responses were recorded. The order of the easy and difficult blocks was counterbalanced across participants. A cognitive test battery was administered after the listening task. **(B)** Each trial began with a 4-s intertrial interval during which participants fixated a central cross. Babble onset preceded the target word by 2-s, and participants heard a single target word (e.g. “pour”) in eight-talker babble. A 2-s silent retention interval followed, after which four written response options appeared and participants selected the word they had heard by key press.

### Materials

#### Word-in-noise task

The British version of the Iowa Test of Consonant Perception (ITCP) was used to assess single-word recognition in noise (Guo et al., 2024). Stimuli were phonetically balanced monosyllabic words with a consonant-vowel-consonant (CVC) structure, spoken by one female and one male speaker with British accents and presented against eight-talker babble constructed from four female and four male British speakers. On each trial, participants heard a target word in background noise and were then shown four response options on screen, selecting the target by pressing the corresponding number key (e.g. ‘shore’, ‘more’, ‘pour’, ‘tore’). The babble was presented at a fixed level of 70 dB SPL. The task was first administered adaptively to estimate each participant’s behavioural threshold. The adaptive track started at 2 dB SNR and used a 1-up/1-down procedure, with step sizes reducing from 2 dB to 1 dB, 0.5 dB and 0.25 dB across the track. The threshold run ended after 15 reversals, and the median of the dB of the last 6 reversals was taken as a behavioural threshold level. During the threshold run, the babble began 1 s before the target word, and trials were separated by a 2-s inter-trial interval. For the main pupillometry task, the word-in-noise task was then administered at two fixed SNRs derived from each participant’s threshold: threshold + 5.5 dB SNR for the easy condition and threshold + 1.5 dB SNR for the difficult condition. Each condition contained 50 trials. No feedback was given except during practice.

#### Cognitive test battery

Participants completed a set of auditory and cognitive tasks after the main pupillometry task. Auditory working memory was assessed using a precision task in which participants held a target sound in memory across a silent delay and then reproduced it by generating and adjusting candidate sounds until they judged the closest match (Lad et al., 2022; Lad et al., 2020). Targets were, alternatively, either 1-s pure tones or 1-s sinusoidally amplitude-modulated white noise bursts with 100% modulation depth. Each target was followed by a 2-s silent retention interval. In the frequency condition, tones ranged from 440 to 880 Hz. In the AM condition, modulation rates ranged from 5 to 20 Hz, and the starting phase of the AM modulator was kept constant across trials. After the delay, participants used a horizontal response scale on which they could move a marker and click with the mouse to play their selected sound. They could listen and readjust as often as they wished, with no time limit, before confirming their match. Each participant completed 32 trials in total, 16 in the frequency domain and 16 in the AM domain. Precision was calculated separately for each domain as the inverse of the standard deviation of matching errors. Matching error was computed on a logarithmic scale as the difference between the target value and the selected value, expressed relative to the target. All stimuli were presented at 70 dB SPL.

Verbal working memory was assessed with the Tompkins Listening Span task (Tompkins et al., 1994). Participants listened to sets of spoken sentences and, for each sentence, judged whether the statement was true or false while also retaining its final word for later recall. Sentences within a set were separated by a 3 s interval, and consecutive sets by a 5 s interval. Task difficulty increased progressively as the number of sentences, and therefore the number of words to be retained, increased. Performance was quantified using a combined error score, calculated by summing errors from the true/false sentence judgements and final-word recall (Tompkins et al., 1994). Lower combined error scores indicated better auditory working memory performance.

Non-verbal intelligence was assessed with a matrix reasoning task (MTX) drawn from the Matrix Reasoning Item Bank (MaRs-IB; Chierchia et al. (2019)), as implemented in (Benzaquén et al., 2025). Across 30 trials, participants completed visual patterns by selecting the shape that correctly finished each matrix. The first four trials were treated as practice, and performance was scored as the number of matrices solved correctly across the remaining 26. To discourage participants from dwelling on any one item, each trial had a 30-s time limit, and a countdown timer was displayed during the final 5s.

Participants also completed paper-based measures of attention and executive function, including the Stroop task and Trail Making Test A and B. In the Stroop task, participants completed one control sheet with colour patches and two interference sheets containing either colour names or colour-related words. They were instructed to name the ink colour of each item as quickly and accurately as possible. Two Stroop interference scores were calculated by subtracting the colour-patch completion time from the completion time for each interference condition, giving separate indices of colour name and colour-related word interference. Higher scores indicated greater interference, and poorer performance. In the Trail Making Test, participants completed Part A, in which they connected numbered circles in ascending order as quickly as possible, and Part B, in which they alternated between numbers and letters in ascending and alphabetical sequence. Completion time was used as the outcome measure for each part. Longer times indicated poorer performance.

#### Processing of pupillometry data and analysis

Pupillometry data were analysed in MATLAB R2024a. Data from the left eye were analysed when possible. During recording, participants were instructed to maintain fixation on a central cross. Blinks, including a 150 ms window before and after each blink, were treated as missing data. Samples were also treated as missing if gaze position fell outside a 100 pixel radius around the centre of the fixation cross. Trials were excluded if more than 50% of samples were missing. Participants were excluded from further analysis if more than 50% of data were invalid in either listening block after preprocessing. This led to the exclusion of nine participants, leaving a final sample of 52 adults.

#### Pupil-size analysis

Pupil data were epoched from −1 to 5 s relative to babble onset, separately for the easy and difficult listening conditions. For each participant, pupil-size normalisation was based on the dynamic range of the pupil response to white and black screen recordings. Mean pupil size was calculated separately for the white and black screen recordings using the 10-20 s window after screen onset. Each screen recording lasted 30 s. The pupil dynamic range was defined as the difference between mean pupil size during the black screen and mean pupil size during the white screen. Following trial rejection, missing samples were interpolated using cubic interpolation. Trials were then screened for outlying data points relative to the condition mean. Trials were excluded if 10% or more of their samples were identified as outlying, defined as exceeding 3 SD from the condition mean. Pupil traces were then normalised by subtracting the participant’s mean white-screen pupil size and dividing by their pupil dynamic range. This produced a normalised pupil-size measure that expressed task-evoked pupil responses relative to each participant’s own visually evoked pupil range. Pupil responses were baseline corrected from the −0.2 to 0 s pre-stimulus window.

#### Microsaccade analysis

Microsaccades were detected from the continuous binocular eye-movement recordings using a velocity-based procedure (Contadini-Wright et al., 2023; Engbert & Kliegl, 2003). Because binocular data were required for microsaccade detection, six additional participants were excluded from this analysis because their data had been recorded from one eye only. The microsaccade analysis therefore included 46 participants. Blinks were first identified from the raw pupil trace and excluded from the analysis. Microsaccades were detected separately for the left and right eyes using a velocity threshold of six times the median-based estimate of noise for each participant. Candidate events were retained if their duration fell between 5 and 100 ms. Successive microsaccades were required to be separated by at least 50 ms. Microsaccades were classified as binocular when they were detected in both eyes and their onset disparity was less than 10 ms. Microsaccades were epoched from −1 to 5 s relative to babble onset, separately for the easy and difficult listening conditions. For each participant and condition, microsaccade event time series were summed across trials and normalised by the number of valid trials and the sampling rate to obtain microsaccade rate in events per second. The resulting rate time series was smoothed with a causal kernel of the form w(t) ∝ α²t·e^(−αt) (a function with rate parameter α = 1/50 ms), following previous microsaccade work (Contadini-Wright et al., 2023). The remaining epoched microsaccade event series were retained for subsequent microsaccade rate analysis. Microsaccade-rate time series were baseline corrected using the −0.2 to 0 s pre-stimulus window.

#### Statistical analysis

We carried out all statistical analyses in MATLAB R2024a. Behavioural accuracy was compared between the easy and difficult conditions using paired t tests, for all participants and separately for younger and middle-aged listeners. To determine whether the two age groups were affected by task difficulty differently, we compared the difficult-minus-easy difference between younger and middle-aged adults using an independent-samples t test. We used a nonparametric bootstrap procedure to analyse pupil dilation and microsaccade rate continuously from babble onset to the end of the retention period (0-5 s) (Efron & Tibshirani, 1993). For each participant, a difficult-minus-easy difference series was computed across the epoched time window. These difference series were then resampled across participants with replacement over 1000 iterations, and the mean difference was recomputed on each iteration. Two-tailed p values identifying significant time points were obtained from the proportion of bootstrap iterations falling above or below zero. The 95% confidence intervals were defined by the 2.5-97.5% of the bootstrap distribution. To account for multiple comparisons across time points, p values were corrected using the Benjamini–Hochberg false discovery rate procedure (Benjamini & Hochberg, 1995). We also calculated peak latency, defined for each participant as the time of maximum dilation within the analysis window, and was compared between the easy and difficult conditions using a paired t test. To determine whether the effect of task difficulty on pupil dilation differed between age groups, we calculated the mean difficult-minus-easy difference for each participant across the 0–5 s window. These differences were compared between groups using a two-tailed permutation test in which age-group labels were randomly shuffled 1,000 times. Finally, in the exploratory analysis of the cognitive correlates of listening effort, partial Spearman correlations were calculated at each time point between pupil dilation in the difficult condition and each cognitive measure while controlling for age. This allowed us to capture temporally specific associations, as different cognitive abilities may contribute to listening effort at different stages of the trial. These exploratory correlations were evaluated at p < .05 and were not corrected for multiple comparisons.

## Results

### Behavioural performance

The behavioural thresholds used to set the easy and difficult SNRs did not differ significantly between younger (Mean = −4.86 dB SNR, SD = 1.67 dB) and middle-aged adults (Mean = −3.70 dB SNR, SD = 2.94 dB) (t(41.89) = −1.75, p = .087). As expected, participants performed less accurately in the difficult condition (Mean = 65.08%, SD = 14.24%) than in the easy condition (Mean = 83.23%, SD = 9.37%), suggesting that the SNR manipulation produced the intended difference in listening difficulty (t(51) = 11.05, p < .001, Figure 3C).

**Figure 3.**
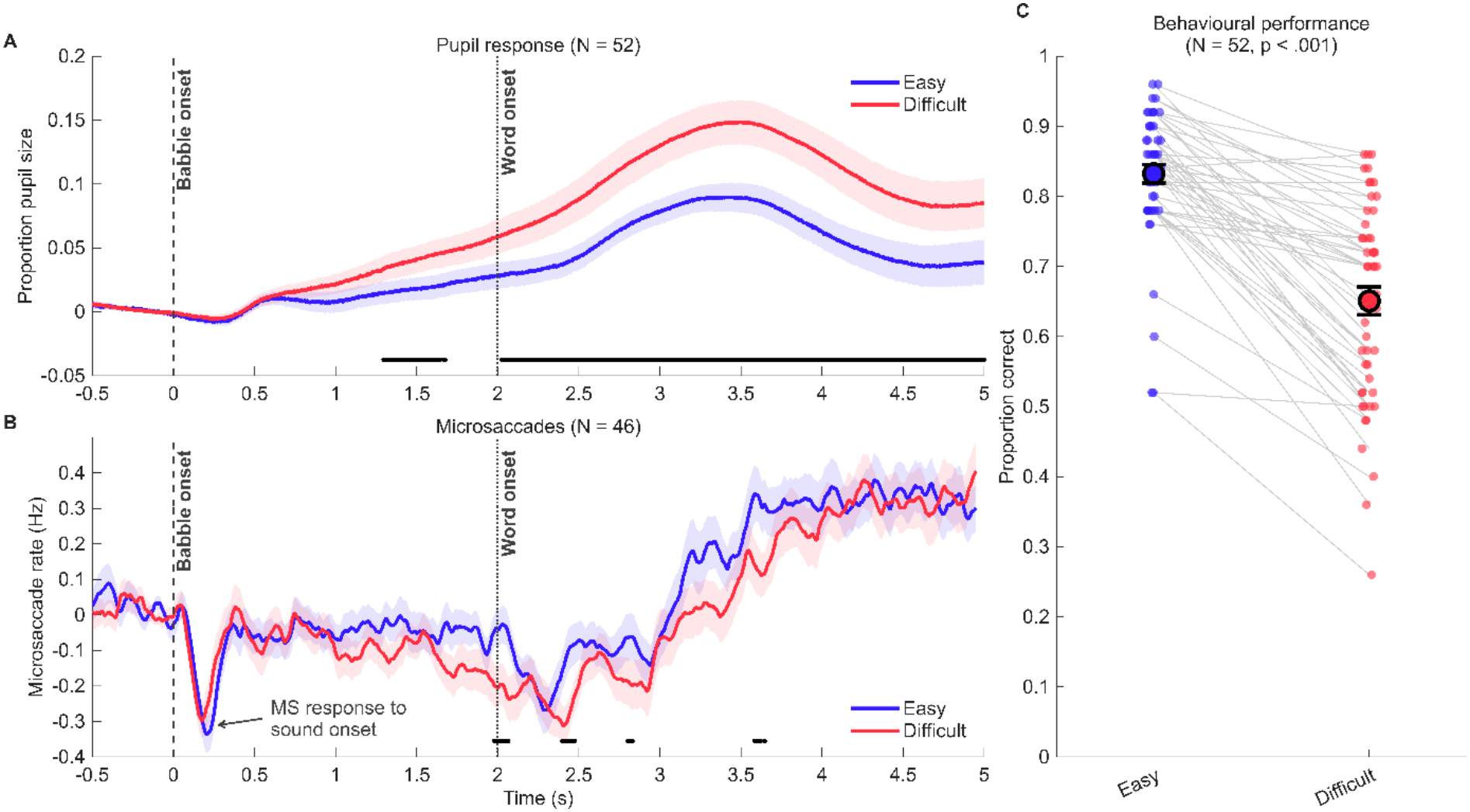
Pupil dilation, microsaccade rate and behavioural performance in the easy and difficult listening conditions. **(A)** Mean pupil responses for the 52 participants. Pupil dilation was greater in the difficult than in the easy condition across a brief interval before target-word onset and a sustained period extending through word presentation and the retention interval. **(B)** Mean microsaccade rate for the 46 participants with binocular recordings. Both conditions showed a marked microsaccadic inhibition following babble onset, while greater inhibition in the difficult condition emerged across several discrete intervals around target-word presentation and the subsequent retention period. **(C)** Behavioural accuracy for the 52 participants. Individual data are connected across conditions, and the larger symbols represent group means with SEM error bars. Blue and red traces indicate the easy and difficult conditions, respectively, and shaded regions represent standard error. Babble onset occurred at 0 s and target-word onset at 2 s, while the retention period began at 3 s. Black horizontal markers indicate time points with a significant difference between conditions after correction for multiple comparisons.

### Task difficulty modulates pupil responses to isolated words

Pupil responses to easy and difficult conditions are shown in Figure 3. Continuous time-series analysis revealed significantly greater dilation in the difficult than in the easy condition. The pupil responses began to diverge significantly during the babble-only period, and showed a sustained difference from just before target-word onset until the end of the retention period. In both conditions, pupil size continued to increase after word onset and peaked after word offset. Peak latency did not differ between conditions, occurring at 3.34 s in the easy condition (SEM = 0.12 s) and 3.31 s in the difficult condition (SEM = 0.11 s) (t(51) = −0.21, p = .833). The difficult listening condition therefore elicited a larger and more sustained pupil response without shifting the timing of the peak, demonstrating sensitivity to listening difficulty during isolated-word recognition.

### Microsaccade rate tracks listening difficulty at the single-word level

A successful task difficulty manipulation was achieved in this study, as shown by significant performance differences between the easy and difficult conditions and significantly greater pupil dilation during difficult listening. Similar to the pupil response, microsaccade-rate analysis also revealed a significant effect of task difficulty, as participants showed greater microsaccadic inhibition in the difficult than in the easy condition during target-word presentation and the subsequent retention period. Although the difference between easy and difficult microsaccade rates first became significant around target-word onset, microsaccade rate began to decrease approximately 0.5 s before the target. This may reflect anticipation of the upcoming word, as the timing of target presentation was predictable across trials. Unlike the sustained difference observed for pupil dilation, the microsaccade effect was temporally discrete, occurring primarily during target-word presentation and across brief intervals after word offset. Microsaccade rate responses for both conditions are shown in Figure 3.

### Pupil and microsaccade responses show distinct patterns across younger and middle-aged adults

The effect of task difficulty was evident in both age groups. Younger participants (n = 25) scored 84.48% (SD = 8.39%) in the easy condition and 64.72% (SD = 12.90%) in the difficult condition (t(24) = 7.87, p < .001). Middle-aged participants (n = 27) scored 82.07% (SD = 10.22%) and 65.41% (SD = 15.63%), respectively (t(26) = 7.75, p < .001). The magnitude of the reduction in accuracy from the easy to the difficult condition did not differ significantly between age groups (t(48.18) = 0.94, p = .354).

The effect of listening difficulty on pupil dilation showed differences across the two age-stratified analyses (Figure 4A-B). In middle-aged adults, the difficult condition elicited significantly greater dilation than the easy condition from approximately 0.7 s after babble onset until the end of the retention period, indicating a gradual build-up in cognitive load. Because this divergence between conditions began well before the target word, it may reflect anticipation of difficulty, as SNR was fixed within blocks and therefore predictable. In younger adults, the difficult condition also elicited larger pupil dilation than the easy condition, but no time points reached significance after correction for multiple comparisons.

**Figure 4.**
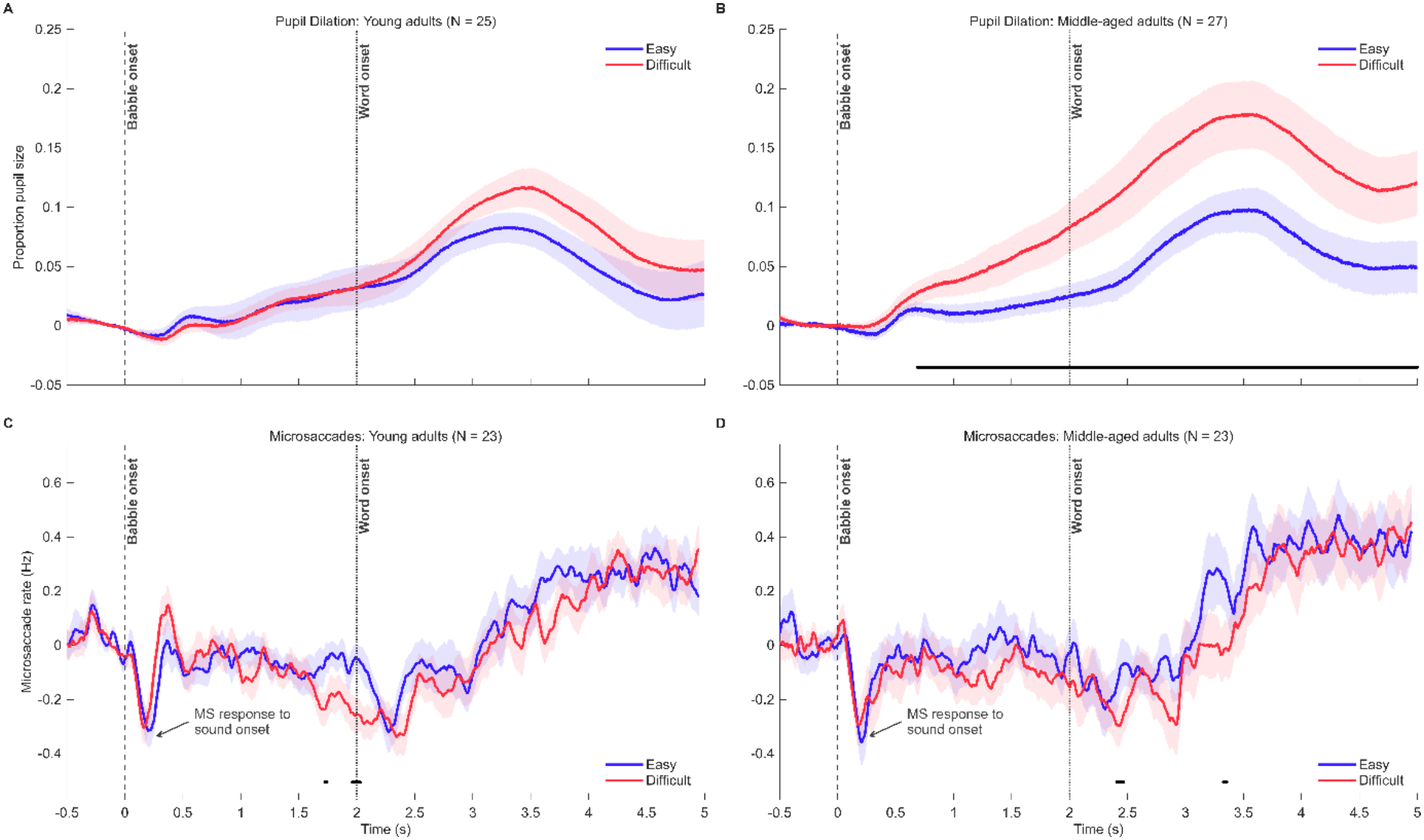
Pupil dilation and microsaccade rate in younger and middle-aged adults. Mean pupil responses are shown for younger adults (N = 25, A) and middle-aged adults (N = 27, B). In younger adults, pupil dilation was greater in the difficult condition, but no time points reached significance after correction for multiple comparisons. In middle-aged adults, the difficult condition elicited significantly greater dilation across a sustained period beginning during the babble-only interval and continuing until the end of the retention period. Mean microsaccade rates are shown for younger adults (N = 23, C) and middle-aged adults (N = 23, D). Greater microsaccadic inhibition in the difficult condition occurred shortly before and around target-word onset in younger adults, whereas significant differences in middle-aged adults emerged later, mainly around word offset and during the retention period. Blue and red traces indicate the easy and difficult conditions, respectively, and shaded regions represent standard error. Babble onset occurred at 0 s and target-word onset at 2 s. Black horizontal markers indicate time points with a significant difference between conditions after correction for multiple comparisons.

Pupil traces were normalised to each participant’s own pupil dynamic range, so differences in response magnitude between the groups are not attributable to age-related changes in pupil size. We therefore calculated the mean difficult-easy difference for each participant across the analysis window (0-5 s, from babble onset to the end of the retention period) and compared these values between groups using a permutation test. The difficult-easy difference was larger in middle-aged adults (Mean = 0.056, SEM = 0.017) than in younger adults (Mean = 0.014, SEM = 0.012) (p = .040).

Microsaccade responses are shown in Figure 4C-D. Both groups showed the expected inhibition following babble onset and a subsequent reduction in microsaccade rate during the difficult condition. Interestingly, these significant differences emerged at different time points in the trial. In younger adults, greater microsaccadic inhibition in the difficult condition emerged shortly before and around target-word onset. In middle-aged adults, the significant differences occurred later, mainly around word offset and during the retention period.

### Cognitive correlates of listening effort indexed by pupil size

Listening effort reflects the allocation of cognitive resources to a listening task, but it remains an open question which specific cognitive abilities are recruited when that task is speech-in-noise recognition. The single-word paradigm used here isolates the effort of recognising degraded speech from the additional working memory and syntactic demands of sentence comprehension, providing a better opportunity in which to address this question. We therefore administered a cognitive test battery and examined how individual differences in these measures related to the pupil response. Correlations were computed against the difficult condition, in which listening effort is greater than in the easy condition while performance remains above floor, so that pupil dilation reflects engaged effort. We had no prior hypothesis about which part of the trial would be most informative because pupil responses to cognitive load develop slowly, often beginning before target onset and peaking after target offset. We therefore calculated Spearman correlations between pupil dilation and each cognitive measure continuously at every time point across the analysis window (0-5 s relative to babble onset). Given the group difference in pupil responses reported above and the potential association between cognitive functioning and age, partial correlations were calculated while controlling for age.

After controlling for age, larger pupil dilation in the difficult condition remained consistently associated with poorer cognitive performance. Better matrix reasoning was associated with smaller pupil responses from approximately 0.7 to 1.4 s after babble onset (ρ ≈ −.33). Higher auditory working memory precision showed the same pattern in both domains in which frequency precision correlated with smaller pupil responses from approximately 1.3 to 2.0 s (ρ ≈ −.34) and amplitude-modulation precision showed the same association across an earlier interval from approximately 1.3 to 2.4 s and a later one from approximately 4.1 to 4.8 s (ρ ≈ −.34). Both Stroop measures showed the same overall direction, as greater interference was associated with larger pupil responses. The colour-name effect was significant from approximately 1.0 to 1.5 s and from 2.0 to 2.7 s (ρ ≈ .31). The colour-related word effect emerged from approximately 0.9 to 1.5 s, followed by a shorter interval from approximately 2.3 to 2.5 s (ρ ≈ .30). No significant correlations were observed for Listening Span performance or either Trail Making measure. Figure 5 shows the continuous partial correlations between pupil dilation and each cognitive measure after controlling for age.

**Figure 5.**
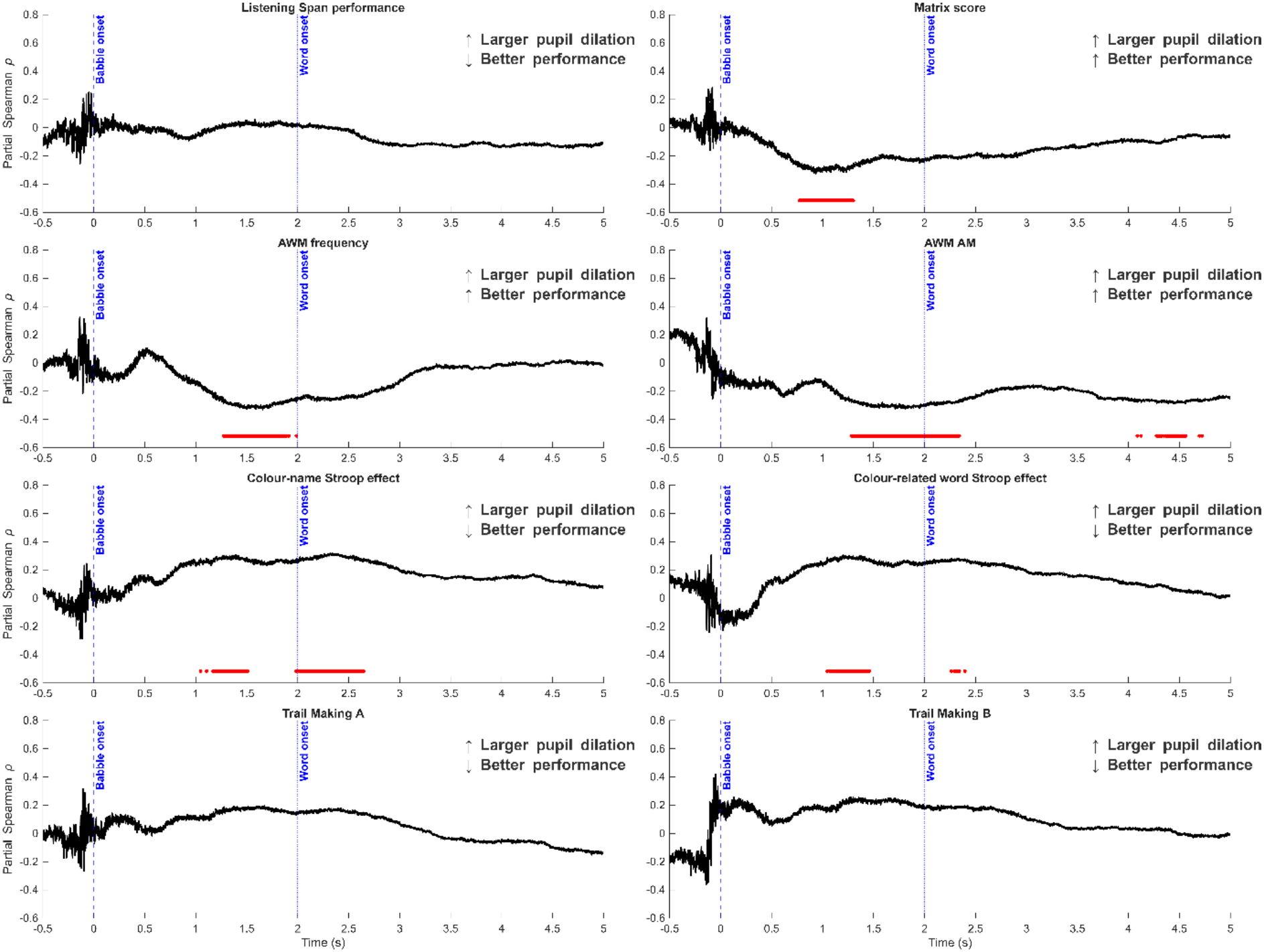
Continuous correlations between pupil dilation during difficult listening and cognitive performance. Partial Spearman correlations were calculated at each time point across the 0-5 s analysis window while controlling for age. Black traces show the partial correlation coefficient for Listening Span, Matrix reasoning, auditory working memory frequency and amplitude-modulation precision, the colour-name and colour-related word Stroop effects, and Trail Making Tests A and B. Babble onset occurred at 0 s and target-word onset at 2 s, as indicated by the blue vertical lines. Red horizontal markers indicate time points showing significant correlations. Higher scores reflect better performance for Listening Span, Matrix reasoning and the auditory working memory measures, whereas smaller Stroop effects and shorter Trail Making completion times reflect better performance.

Together, these exploratory results indicate that greater pupil-linked effort during single-word recognition in noise is associated with lower performance on independent measures of non-verbal reasoning, auditory working memory and executive control, but not with verbal span or processing speed. That these associations persisted after controlling for age indicates they are not solely attributable to age-related differences in either pupil responsiveness or cognitive performance. They should nonetheless be treated carefully, as we did not correct for multiple comparisons in this exploratory analysis, although the direction of association was consistent across the significant correlations.

## Discussion

The present study examined pupil dilation and microsaccade rate during the recognition of isolated words in noise under easy and difficult listening conditions. Here we aimed to reduce the additional demands associated with sentence comprehension which allows the effort involved in recognising degraded speech to be examined more directly. Pupil dilation was greater in the difficult than the easy condition, consistent with the sustained arousal and effort that accompany more demanding listening. Microsaccade rate also distinguished the two conditions, and we found greater microsaccadic inhibition during difficult listening. Unlike the pupil difference, this effect was temporally confined to the period around target-word presentation. Both markers were therefore sensitive to listening difficulty at the level of single words, extending to single word recognition effects previously established only for sentences.

### Both pupil size and microsaccade rate are sensitive to listening difficulty at the single-word level

Previous work has consistently shown that pupil dilation increases when speech intelligibility is reduced or listening conditions become more difficult (Koelewijn et al., 2014; Ohlenforst et al., 2017; Winn et al., 2015; Zekveld et al., 2010, 2011). Here we extend this work by showing that the difficulty effect, larger pupil dilation in the difficult than the easy condition, is present for single words. Single-word recognition places fewer demands on syntax, working memory and semantic integration than sentence listening. Single word listening may therefore offer an alternative for measuring the effort specifically involved in recognising degraded speech, with less contamination from the cognitive load of sentence comprehension. Previous studies using single-word paradigms have been inconsistent. Some studies found no reliable difficulty effect (Lau et al., 2019), whereas others did (Colby & McMurray, 2021; Kuchinsky et al., 2013). This appears to depend on task design, as certain conditions modulate the success of single-word paradigms in eliciting a measurable effort response (Colby & McMurray, 2021; Winn, 2023). Several aspects of the present design may have contributed to the significant separation between conditions. For example, babble began 2 s before the target word, and the blocked structure of the pupillometry task meant difficulty was predictable within a block, so babble onset provided a timing cue that may have prompted participants to allocate resources ahead of the target in the difficult condition. In addition, the response alternatives were phonologically similar, requiring participants to identify the target among competing words and potentially increasing their engagement with the target speech. Together present findings suggest that single words can index listening effort specific to speech-in-noise recognition while reducing the cognitive demands of sentence listening. Consistent with Colby and McMurray (2021), we found no significant difference in peak latency between the difficult and easy conditions despite the difference in peak amplitude, unlike earlier studies reporting increased latencies with degraded sentence listening (Zekveld et al., 2010; Zhang et al., 2022). One possibility is that the latency shifts reported for sentences reflect the additional demands of sentence processing, which are absent for single words.

In the microsaccade analysis, we observed greater inhibition in the difficult than the easy condition. This is consistent with recent work reporting reduced eye movements or microsaccade rate during speech-in-noise listening with sentences or longer story-like stimuli, proposed as indices of instantaneous attention (Contadini-Wright et al., 2023; Cui & Herrmann, 2023; Herrmann et al., 2026; Herrmann & Ryan, 2024; Herrmann et al., 2025). The present study extends these findings by showing that MS inhibition can track listening demand at the level of an individual word. This inhibition was temporally precise and occurred mainly around target-word presentation, suggesting that microsaccade rate reflected the momentary allocation of attention when access to the speech signal was most important. However, we also found brief intervals of significantly reduced microsaccade rate after word offset during the retention period. This might suggest that microsaccade rate also reflects the cognitive effort involved in decision-making, or in maintaining the recognised word in short-term memory before the response alternatives appeared. This can be further supported by Loughnane et al. (2018), who found that microsaccades are suppressed throughout decision formation until the response is made, possibly to protect the accumulation of sensory evidence. Interestingly, although the significant differences between conditions occurred mainly around target-word presentation and during brief periods of retention, the separation between the easy and difficult traces began approximately 0.5 s before word onset. Given that the timing of the target word was fixed across trials, listeners may have begun allocating attentional resources just before the target appeared. This early reduction may therefore represent a form of ‘preparatory response’ to the predictable arrival of the target word.

### Listening difficulty produces distinct ocular response patterns across younger and middle-aged adults

Greater pupil dilation has previously been shown in older listeners, indicating a greater degree of listening effort (McGarrigle et al., 2021). Importantly, we normalised pupil size to each participant’s own pupil dynamic range, which allows age-sensitive comparisons that are not confounded by age-related changes in baseline pupil size or responsiveness. Although the present sample did not include older adults, our age-stratified analysis showed that middle-aged adults (36-65 years old) were more affected by the task difficulty manipulation than younger adults (20-35 years old), exhibiting a larger difference in pupil dilation between the difficult and easy conditions despite similar behavioural accuracy and clinically normal hearing across the two groups. It appears that middle-aged adults required more cognitive resources than younger adults to achieve the same level of performance. This is consistent with evidence that the cognitive cost of speech-in-noise listening increases with age (Anderson Gosselin & Gagné, 2011; Ward et al., 2017) and suggests that such costs may already be evident in middle age. One recent study by Riley et al. (2024) found that baseline pupil size and dynamic range decreased progressively with age, whereas pupil responses to behaviourally relevant auditory targets increased in middle age before declining in older adulthood. They interpreted this as compensatory engagement of the LC noradrenergic system in midlife, in which increased gain helps preserve performance as cognitive demands begin to rise. The greater pupil response we saw in middle-aged listeners may similarly be a result of a compensatory increase in LC-mediated gain that helps maintain performance under greater listening demands. Speech-in-noise ability varies substantially across individuals, so listening effort is best measured under individually adjusted conditions, as we did here by setting SNRs relative to each participant’s own threshold. Even when listening conditions and behavioural performance are equated in this way, however, the effort recruited to reach that performance still appears to differ between individuals and, as our age-stratified results show, between younger and middle-aged listeners, indicating that effort is a distinct, individually variable phenomenon rather than one fixed by intelligibility alone (Winn & Teece, 2021).

Microsaccade rate remained sensitive to listening difficulty in both age groups, consistent with previous work showing that eye movements decrease during more demanding listening in both younger and older adults (Herrmann & Ryan, 2024; Herrmann et al., 2025). Younger adults showed greater MS inhibition shortly before and around target-word onset, whereas the effect in middle-aged adults emerged later, mainly around word offset and during the retention period. The earlier inhibition in younger adults may reflect anticipatory preparation and rapid attention engagement with the target word (Abeles et al., 2020), while the later response in middle-aged adults may indicate less precise timing (Zanto et al., 2011) or continued maintenance after word offset. This tentative difference remains to be confirmed with a direct comparison in future work.

### Cognitive correlates of listening effort

Listening effort is a multidimensional construct shaped not only by task demands but also by the cognitive resources available to the listener and their motivation to invest those resources, as proposed by The Framework for Understanding Effortful Listening (Francis & Love, 2020; Pichora-Fuller et al., 2016). However, which specific cognitive abilities matter for effort, and in what direction, remains unclear. The Ease of Language Understanding model predicts that greater cognitive capacity facilitates compensation for degraded speech and may therefore reduce effort (Rönnberg et al., 2013). In contrast, Zekveld et al. (2011) found that better linguistic abilities were associated with greater pupil dilation during listening, suggesting that higher-capacity listeners may instead invest more resources during challenging listening. Here, greater pupil dilation was associated with poorer performance across non-verbal reasoning, AWM and inhibitory control. This pattern cannot be attributed to age, since pupil size was normalised to each participant’s dynamic range and the correlations were partial, controlling for age. It instead suggests that poorer cognitive capacity listeners recruited more effort to recognise single words in noise.

Overall, this study shows that both pupil dilation and microsaccade inhibition track listening difficulty during single-word recognition in noise, extending to isolated words effects previously established only for sentences. Middle-aged adults showed a greater pupil response to task difficulty despite behavioural performance similar to younger adults, which may reflect the compensatory recruitment of additional cognitive resources. Finally, exploratory analyses suggested that greater pupil dilation was associated with poorer cognitive performance, providing preliminary evidence that individual cognitive capacity contributes to the effort required to recognise degraded speech.

## Additional Information

### Competing interests

The authors declare no competing interests.

### Author contributions

Hasan Colak: conceptualisation, study design, data collection, data analysis, data interpretation, manuscript writing

Ester Benzaquén: conceptualisation, study design, data interpretation

Mert Huviyetli: conceptualisation, study design, data interpretation

Xiaoxuan Guo: conceptualisation, study design,

Helena Eschemann: conceptualisation, study design, data collection

William Sedley: conceptualisation, study design, data interpretation

Timothy D. Griffiths: conceptualisation, study design, data interpretation, funding.

### Data Availability Statement

The data that support the findings of this study are available upon request.

### Funding

This work was supported by the MRC [grant number 815 MR/T032553/1].

## Acknowledgments

We thank all participants who volunteered and contributed to this study.

## Notes

### Competing Interest Statement

The authors have declared no competing interest.

## References

Abeles, D., Amit, R., Tal-Perry, N., Carrasco, M., & Yuval-Greenberg, S. (2020). Oculomotor inhibition precedes temporally expected auditory targets. Nature Communications, 11(1), 3524. 10.1038/s41467-020-17158-9

Anderson Gosselin, P., & Gagné, J. P. (2011). Older adults expend more listening effort than young adults recognizing speech in noise. J Speech Lang Hear Res, 54(3), 944–958. 10.1044/1092-4388(2010/10-0069)

Aston-Jones, G., & Cohen, J. D. (2005). An integrative theory of locus coeruleus-norepinephrine function: adaptive gain and optimal performance. Annu Rev Neurosci, 28, 403–450. 10.1146/annurev.neuro.28.061604.135709

Benjamini, Y., & Hochberg, Y. (1995). Controlling the False Discovery Rate: A Practical and Powerful Approach to Multiple Testing. Journal of the Royal Statistical Society: Series B (Methodological), 57(1), 289–300. 10.1111/j.2517-6161.1995.tb02031.x

Benzaquén, E., Çolak, H., Guo, X., Lad, M., Rushton, S. P., & Griffiths, T. D. (2025). Auditory-cognitive contributions to speech-in-noise perception determined with structural equation modelling of a large sample. Sci Rep, 15(1), 34915. 10.1038/s41598-025-18800-6

Chierchia, G., Fuhrmann, D., Knoll, L. J., Pi-Sunyer, B. P., Sakhardande, A. L., & Blakemore, S. J. (2019). The matrix reasoning item bank (MaRs-IB): novel, open-access abstract reasoning items for adolescents and adults. R Soc Open Sci, 6(10), 190232. 10.1098/rsos.190232

Colby, S., & McMurray, B. (2021). Cognitive and Physiological Measures of Listening Effort During Degraded Speech Perception: Relating Dual-Task and Pupillometry Paradigms. *J Speech Lang Hear Res*, 64(9), 3627–3652. 10.1044/2021_jslhr-20-00583

Contadini-Wright, C., Magami, K., Mehta, N., & Chait, M. (2023). Pupil Dilation and Microsaccades Provide Complementary Insights into the Dynamics of Arousal and Instantaneous Attention during Effortful Listening. J Neurosci, 43(26), 4856–4866. 10.1523/jneurosci.0242-23.2023

Cui, M. E., & Herrmann, B. (2023). Eye Movements Decrease during Effortful Speech Listening. J Neurosci, 43(32), 5856–5869. 10.1523/jneurosci.0240-23.2023

Efron, B., & Tibshirani, R. (1993). An Introduction To The Bootstrap. In (Vol. 89, pp. 436). 10.2307/2291020

Engbert, R., & Kliegl, R. (2003). Microsaccades uncover the orientation of covert attention. Vision Res, 43(9), 1035–1045. 10.1016/s0042-6989(03)00084-1

Francis, A. L., & Love, J. (2020). Listening effort: Are we measuring cognition or affect, or both? Wiley Interdiscip Rev Cogn Sci, 11(1), e1514. 10.1002/wcs.1514

Guo, X., Benzaquén, E., Holmes, E., Choi, I., McMurray, B., Bamiou, D. E., Berger, J. I., & Griffiths, T. D. (2024). British version of the Iowa test of consonant perception. JASA Express Lett, 4(12). 10.1121/10.0034738

Hafed, Z. M., Goffart, L., & Krauzlis, R. J. (2009). A neural mechanism for microsaccade generation in the primate superior colliculus. Science, 323(5916), 940–943. 10.1126/science.1166112

Herrmann, B., Fink, L. K., Pandey, P. R., Johnsrude, I. S., & Ryan, J. D. (2026). The Listening Effort Profile of Eye Movements: Easy, Difficult, and Impossible Speech Comprehension. bioRxiv, 2026.2006.2030.735702. 10.64898/2026.06.30.735702

Herrmann, B., & Ryan, J. D. (2024). Pupil Size and Eye Movements Differently Index Effort in Both Younger and Older Adults. J Cogn Neurosci, 36(7), 1325–1340. 10.1162/jocn_a_02172

Herrmann, B., Scharf, F., & Widmann, A. (2025). Eye movements of younger and older adults decrease during story listening in background noise. Hear Res, 468, 109447. 10.1016/j.heares.2025.109447

Hsu, T.-Y., Chen, J.-T., Tseng, P., & Wang, C.-A. (2021). Role of the frontal eye field in human microsaccade responses: A TMS study. Biological Psychology, 165, 108202. 10.1016/j.biopsycho.2021.108202

Huviyetli, M., Contadini-Wright, C., & Chait, M. (2026). Age-related differences in resting and event-evoked ocular response dynamics. Neurobiology of Aging, 168. 10.1016/j.neurobiolaging.2026.08.001

Joshi, S., & Gold, J. I. (2020). Pupil Size as a Window on Neural Substrates of Cognition. Trends Cogn Sci, 24(6), 466–480. 10.1016/j.tics.2020.03.005

Koelewijn, T., Zekveld, A. A., Festen, J. M., & Kramer, S. E. (2014). The influence of informational masking on speech perception and pupil response in adults with hearing impairment. J Acoust Soc Am, 135(3), 1596–1606. 10.1121/1.4863198

Kuchinsky, S. E., Ahlstrom, J. B., Vaden, K. I., Jr., Cute, S. L., Humes, L. E., Dubno, J. R., & Eckert, M. A. (2013). Pupil size varies with word listening and response selection difficulty in older adults with hearing loss. Psychophysiology, 50(1), 23–34. 10.1111/j.1469-8986.2012.01477.x

Lad, M., Billig, A. J., Kumar, S., & Griffiths, T. D. (2022). A specific relationship between musical sophistication and auditory working memory. Sci Rep, 12(1), 3517. 10.1038/s41598-022-07568-8

Lad, M., Holmes, E., Chu, A., & Griffiths, T. D. (2020). Speech-in-noise detection is related to auditory working memory precision for frequency. Sci Rep, 10(1), 13997. 10.1038/s41598-020-70952-9

Lau, M. K., Hicks, C., Kroll, T., & Zupancic, S. (2019). Effect of Auditory Task Type on Physiological and Subjective Measures of Listening Effort in Individuals With Normal Hearing. Journal of Speech, Language, and Hearing Research, 62(5), 1549–1560. doi:10.1044/2018_JSLHR-H-17-0473

Loughnane, G. M., Newman, D. P., Tamang, S., Kelly, S. P., & O’Connell, R. G. (2018). Antagonistic Interactions Between Microsaccades and Evidence Accumulation Processes During Decision Formation. J Neurosci, 38(9), 2163–2176. 10.1523/jneurosci.2340-17.2018

McGarrigle, R., Knight, S., Rakusen, L., Geller, J., & Mattys, S. (2021). Older adults show a more sustained pattern of effortful listening than young adults. Psychol Aging, 36(4), 504–519. 10.1037/pag0000587

Ohlenforst, B., Zekveld, A. A., Lunner, T., Wendt, D., Naylor, G., Wang, Y., Versfeld, N. J., & Kramer, S. E. (2017). Impact of stimulus-related factors and hearing impairment on listening effort as indicated by pupil dilation. Hear Res, 351, 68–79. 10.1016/j.heares.2017.05.012

Pichora-Fuller, M. K., Kramer, S. E., Eckert, M. A., Edwards, B., Hornsby, B. W., Humes, L. E., Lemke, U., Lunner, T., Matthen, M., Mackersie, C. L., Naylor, G., Phillips, N. A., Richter, M., Rudner, M., Sommers, M. S., Tremblay, K. L., & Wingfield, A. (2016). Hearing Impairment and Cognitive Energy: The Framework for Understanding Effortful Listening (FUEL). Ear Hear, 37 Suppl 1, 5s–27s. 10.1097/aud.0000000000000312

Riley, E., Turker, H., Wang, D., Swallow, K. M., Anderson, A. K., & De Rosa, E. (2024). Nonlinear changes in pupillary attentional orienting responses across the lifespan. Geroscience, 46(1), 1017–1033. 10.1007/s11357-023-00834-1

Rolfs, M. (2009). Microsaccades: small steps on a long way. Vision Res, 48(20), 2415–2441. 10.1016/j.visres.2009.08.010

Rönnberg, J., Lunner, T., Zekveld, A., Sörqvist, P., Danielsson, H., Lyxell, B., Dahlström, O., Signoret, C., Stenfelt, S., Pichora-Fuller, M. K., & Rudner, M. (2013). The Ease of Language Understanding (ELU) model: theoretical, empirical, and clinical advances. Front Syst Neurosci, 7, 31. 10.3389/fnsys.2013.00031

Tompkins, C. A., Bloise, C. G., Timko, M. L., & Baumgaertner, A. (1994). Working memory and inference revision in brain-damaged and normally aging adults. J Speech Hear Res, 37(4), 896–912. 10.1044/jshr.3704.896

Ward, K. M., Shen, J., Souza, P. E., & Grieco-Calub, T. M. (2017). Age-Related Differences in Listening Effort During Degraded Speech Recognition. Ear Hear, 38(1), 74–84. 10.1097/aud.0000000000000355

Wendt, D., Koelewijn, T., Książek, P., Kramer, S. E., & Lunner, T. (2018). Toward a more comprehensive understanding of the impact of masker type and signal-to-noise ratio on the pupillary response while performing a speech-in-noise test. Hearing Research, 368, 67–78. 10.1016/j.heares.2018.05.006

Winn, M. B. (2023). Time Scales and Moments of Listening Effort Revealed in Pupillometry. Semin Hear, 44(2), 106–123. 10.1055/s-0043-1767741

Winn, M. B., Edwards, J. R., & Litovsky, R. Y. (2015). The Impact of Auditory Spectral Resolution on Listening Effort Revealed by Pupil Dilation. Ear Hear, 36(4), e153–165. 10.1097/aud.0000000000000145

Winn, M. B., & Teece, K. H. (2021). Listening Effort Is Not the Same as Speech Intelligibility Score. Trends Hear, 25, 23312165211027688. 10.1177/23312165211027688

Winn, M. B., Wendt, D., Koelewijn, T., & Kuchinsky, S. E. (2018). Best Practices and Advice for Using Pupillometry to Measure Listening Effort: An Introduction for Those Who Want to Get Started. Trends Hear, 22, 2331216518800869. 10.1177/2331216518800869

Zanto, T. P., Pan, P., Liu, H., Bollinger, J., Nobre, A. C., & Gazzaley, A. (2011). Age-related changes in orienting attention in time. J Neurosci, 31(35), 12461–12470. 10.1523/jneurosci.1149-11.2011

Zekveld, A. A., Kramer, S. E., & Festen, J. M. (2010). Pupil response as an indication of effortful listening: the influence of sentence intelligibility. Ear Hear, 31(4), 480–490. 10.1097/AUD.0b013e3181d4f251

Zekveld, A. A., Kramer, S. E., & Festen, J. M. (2011). Cognitive load during speech perception in noise: the influence of age, hearing loss, and cognition on the pupil response. Ear Hear, 32(4), 498–510. 10.1097/AUD.0b013e31820512bb

Zhang, Y., Malaval, F., Lehmann, A., & Deroche, M. L. D. (2022). Luminance effects on pupil dilation in speech-in-noise recognition. PLoS One, 17(12), e0278506. 10.1371/journal.pone.0278506

